# Improving Generative Molecular Design with On-the-Fly Diversity Metrics

**DOI:** 10.64898/2026.12.14.773882

**Authors:** Jan Marten Winkler, Kenneth López Pérez, Hannes H. Loeffler, Morteza Haghir Chehreghani, Ramón Alain Miranda-Quintana

**Affiliations:** Department of Computer Science and Engineering, Chalmers University of Technology and University of Gothenburg, SE-412 96 Gothenburg, Sweden; Molecular AI, Discovery Sciences, R&D, AstraZeneca, SE-431 83 Gothenburg, Sweden; Department of Chemistry and Quantum Theory Project, University of Florida, Gainesville, Florida 32611, United States

## Abstract

Reinforcement learning (RL) is remarkably effective at steering generative models towards molecules that score well against a given objective, but it is just as effective at getting stuck: agents routinely collapse onto a single, narrow region of chemical space and keep re-sampling minor variations of the same compound. The standard remedy is to penalize molecules that share a Bemis-Murcko scaffold with structures already generated. Scaffolds, however, are an all-or-nothing descriptor, and they are blind to how different two molecules actually are. The natural alternative, penalizing on the basis of fingerprint similarity, has been considered impractical because every standard similarity analysis scales as *O*(*N* ^2^) in the number of molecules kept in memory. Here we show how to overcome this limitation. Using the instant similarity (*i*SIM) formalism and the BitBIRCH clustering algorithm, both of which scale linearly with the number of molecules, we can cluster the complete history of a RL run in the original fingerprint space and update it on the fly, at essentially no cost relative to the generation and scoring steps. We implement this idea as a modular diversity framework in REINVENT, in which any cluster assignment (scaffolds, BitBIRCH, Taylor-Butina, *k*-means) can be combined with any penalty shape and, optionally, with an intrinsic reward. Over three Therapeutics Data Commons oracles and 20 independent runs per condition, the BitBIRCH penalty combined with a soft *tanh* shape and a random network distillation bonus gives remarkably diverse sets of high-scoring molecules, with up to a five-fold increase in the number of #Circles-diverse hits over the best scaffold-based alternative. We also show that the fingerprint type and the clustering threshold can help interpret the final results, and that monitoring scaffold counts alone can be actively misleading.

## 1 Introduction

Bringing a new drug to the market is estimated to require on the order of a billion dollars and more than a decade of work,^1^ and only a vanishingly small fraction of the molecules that could be made are ever examined, with conservative estimates placing the number of synthetically accessible, drug-like structures around 10^33^.^2^ Enumerating that space is hopeless, so the practical question is not how to search it exhaustively, but how to propose a small number of promising compounds without having to look at everything else first. This is the problem generative molecular design tries to solve. Sequence-based models operating over SMILES^3^ strings have been particularly successful at this task, ^4^ since they learn the syntax of chemical structures from large public repositories^5,6^ and can then be steered towards regions of interest.

The steering is usually done with reinforcement learning (RL). In the formulation introduced by Olivecrona *et al*.,^7^ a pre-trained “prior” network is fine-tuned so that the likelihood of a sequence is augmented by a reward computed from a scoring function, or *oracle*. This recipe is at the core of the REINVENT family,^8,9^ which has proven to be a robust recipe. After a few hundred batches, the agent reliably produces molecules that optimize a given oracle. A large body of work has since refined the optimization itself, through experience replay,^10–12^ alternative policy-gradient algorithms, ^13,14^ and more efficient architectures.^15^

The problem is that doing well on the oracle and doing well in a drug discovery project are not the same thing. Oracles are imperfect surrogates, built from finite and biased data, so a molecule that maximizes a predictor could just happen to be in a region where the predictor is wrong. ^16,17^ Real-life projects would be better suited not to just the single best-scoring structure, but a *portfolio* of several chemically diverse series, each scoring well, so that the ones that fail for reasons the oracle never modeled (synthesis, selectivity, toxicity) can be dropped without starting over. Unfortunately, RL agents often fail at delivering this. Once a high-scoring region is found, the policy concentrates on it, the entropy of the generated distribution collapses, and the model spends the rest of its budget producing minor modifications to the same scaffold.^18,19^

A popular solution in this case is to change the objective. Blaschke *et al*.^18^ introduced memory-assisted RL, where a memory of previously generated actives is kept, molecules are bucketed by their Bemis-Murcko (BM)^20^ scaffold, and the reward of a molecule falling into an already-crowded bucket is set to zero. The idea is simple, cheap, and it draws inspiration from the way medicinal chemists think about series. More recently, Svensson *et al*.^21^ studied a wide range of adaptive mechanisms around this theme, including smooth penalty shapes and intrinsic rewards that explicitly pay the agent for novelty, and also explored enforcing diversity at the level of the mini-batch used for the update.^22^

Notice, however, that all of these approaches share a common simplification: diversity is enforced over a *discrete* bucketing of chemical space. Two molecules either share a scaffold or they do not. A single-atom change in a ring can move a compound to a brand new bucket, and a pair of actually unrelated scaffolds could count the same as a pair that differs by one methylene. This clashes with how the diversity of the resulting library is judged. When these methods are assessed, they are usually evaluated with fingerprints: average pairwise Tanimoto similarity, #Circles, internal diversity.^17,23,24^ There is an obvious mismatch between what is optimized and what is measured. This, as we show below, has important practical consequences, since a method can report a large number of unique scaffolds while the corresponding molecules can still end up very close to each other in chemical space.

The reason fingerprints have not been used for the penalty itself is computational. Traditional similarity indices are defined over pairs of molecules, ^25–27^ so quantifying how similar a new batch is to everything seen before demands *O*(|*A*| *·* |*M*|) comparisons for a batch *A* and a memory *M*, and the memory steeply grows at every step. Traditional clustering methods cannot overcome this, with alternatives like Taylor-Butina, ^28,29^ the *de facto* standard in the pharmaceutical industry, requiring the full similarity matrix and therefore scaling as *O*(*N* ^2^) in both time and memory. Over a few thousand steps, with hundreds of molecules generated per step, this cost is simply not affordable inside the inner loop of an RL run. A scaling like this will make the diversity assessment alone the single most expensive step of the whole RL pipeline.

Here, we propose to leverage recent efficient clustering and diversity alternatives to remove this bottleneck. The starting point is the instant similarity (*i*SIM) formalism,^30^ which grew out of the extended similarity indices, ^31,32^ and which shows that the average of all the pairwise comparisons over a set can be obtained from the column-wise sum of the fingerprints alone, in *O*(*N*) operations and without ever building the similarity matrix. This single observation has proven surprisingly far-reaching: it leads to *O*(*N*) diversity selection, ^30,33^ to an exact and efficient route to the *variance* of the similarity distribution, ^34^ activity cliff detection,^35,36^ time-resolved studies of how public libraries grow,^37^ and to chemical space visualization pipelines that handle tens of millions of compounds. ^38^ Most relevant here, *i*SIM is the backbone of BitBIRCH,^39^ a BIRCH-inspired^40^ tree algorithm that clusters binary fingerprints under the Tanimoto index in *O*(*N*) time, and whose clusters are of equal or better quality by standard internal validation metrics. ^39,41^ Its current implementation can cluster a billion molecules on a single workstation. ^42^ Crucially for RL pipelines, BitBIRCH is *online* by construction: molecules are inserted one at a time into a tree whose leaves store only a compact bit feature, so the partition can be updated as the data arrive, with no re-indexing and no need to keep the individual fingerprints around.

This completely removes the obstacle that justified using scaffolds as a surrogate for similarity. In this contribution, we take advantage of this and ask what happens when the diversity of a generative agent is controlled directly in fingerprint space, while the whole pipeline is running seamlessly. In the end, we provide a modular diversity framework for REINVENT in which the *bucketing* of chemical space (BM scaffolds, topological scaffolds, BitBIRCH clusters, Taylor-Butina, *k*-means variants), the *shape* of the penalty applied to crowded buckets (step, linear, *tanh*, sigmoid, erf), and the optional *intrinsic reward* (random network distillation or information entropy) are independent, interchangeable components. Our BitBIRCH-based diversity penalty, which acts as a drop-in replacement for the scaffold filter, keeps the memory footprint of the agent essentially unchanged and adds no measurable overhead to the training loop. We showcase a systematic comparison against the scaffold-based state of the art over three Therapeutics Data Commons oracles^43^ and 20 independent runs per condition, using the #Circles diverse-hits metric^17^ as the primary diversity readout rather than scaffold counts. We also dissect how the fingerprint and the BitBIRCH merge threshold control the *resolution* at which diversity is enforced, resulting in a convenient, interpretable setting in the whole framework.

## 2 Theory and Methods

### 2.1 Generative design as a reinforcement learning problem

We work within the REINVENT framework,^7,9^ where molecules are generated token by token as SMILES strings by a recurrent policy *π*_*θ*_. To generate molecule *A* we start from the state *s*_*t*_ (the partial string), the action *a*_*t*_ is the next token, and the process ends when the termination token is sampled. The likelihood of the complete sequence is

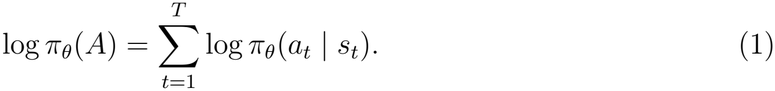

Training starts from a prior network *π*_Prior_ that has been fit to a large set of drug-like molecules and therefore already produces valid, reasonable structures. The agent is then updated so that its likelihood matches an *augmented* likelihood in which the reward *R*(*A*) returned by the scoring function is added to the prior,

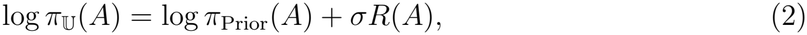

by minimizing the squared difference between the two,

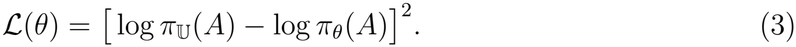

The coefficient *σ* sets how aggressively the agent is allowed to drift away from the prior. Following common practice,^14,18^ we also use an experience replay buffer. A small set of the highest-scoring molecules seen so far is appended to every mini-batch, which stabilizes the update and improves sample efficiency.^10–12^ It is worth remarking that experience replay works by *reusing* past successes, so it favors the opposite direction to the mechanisms we discuss below. The two are not incompatible, as we discuss their balance in upcoming sections.

### 2.2 Instant similarity and BitBIRCH

Everything we do to measure diversity on the fly rests on the instant similarity (*i*SIM) formalism.^30^ Consider a set of *N* molecules represented by binary fingerprints of length *m*, arranged as the rows of a matrix. The first step is to sum the columns of that matrix, which produces a single vector **k** = [*k*_1_, *k*_2_, …, *k*_*m*_], where *k*_*q*_ is simply the number of molecules with an *on* bit in position *q*. The key insight is that **k** already contains everything needed to count coincidences over all the pairs in the set. In column *q* there will be 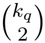 instances in which two *on* bits coincide, 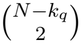 coincidences of *off* bits, and *k*_*q*_(*N − k*_*q*_) mismatches. Summing over all bit positions gives the set-level analogues of the usual similarity counters,

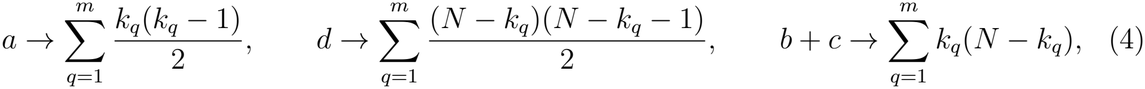

which can be substituted into any similarity index. For the Tanimoto^25^ index, this yields the instant Tanimoto,

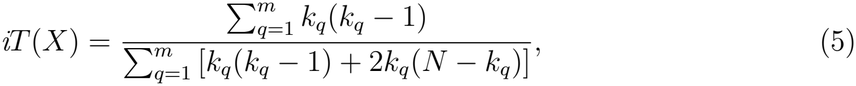

an excellent approximation to the average of all the *N* (*N −* 1)*/*2 pairwise Tanimoto comparisons, obtained in *O*(*N*) operations and without ever generating or storing the similarity matrix.^30^ Lower *iT* values mean a more diverse set, so *iT* is a direct, cheap measure of the internal diversity of any collection of molecules.

BitBIRCH^39^ exploits eq 5 to cluster binary fingerprints in linear time. It stores the data in a tree whose leaves are sub-clusters, each summarized by a bit feature (BF),

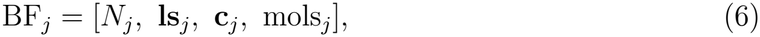

containing the number of molecules in the cluster, the column-wise sum of their fingerprints, the cluster centroid, and the indices of its members. Note that *N*_*j*_ and **ls**_*j*_ are all that is needed to evaluate the properties of the cluster. The centroid follows from a majority vote, **c**_*j*_ = ⌊**ls**_*j*_*/N*_*j*_ +1*/*2⌋, and the diameter of the cluster, defined as the average of all the pairwise separations of its elements, is just the complement of its instant similarity,

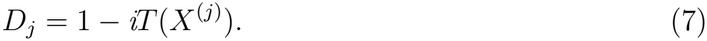

A molecule is accepted into a cluster when the resulting diameter (or, alternatively, radius) stays above a user-defined similarity threshold; otherwise it seeds a new sub-cluster, and a node is split when the branching factor is exceeded. Two features of this construction are critical for the present work. First, the individual fingerprints never have to be kept: a cluster of 10^6^ molecules costs the same to store as a cluster of ten. Second, the algorithm is inherently *online* (molecules are inserted one at a time) so a partition of the entire history of a run can be maintained incrementally, which is precisely the access pattern of an RL loop.

### 2.3 Diversity penalties

Prior work has mostly focused on enforcing diversity through scaffolds. ^18^ This relatively simple structural approach has proven both efficient and effective at generating diverse sets of molecules. More elaborate schemes based on fingerprint representations have been studied only to a limited extent, and mostly in combination with scaffolds. ^21,22^ Here we introduce diversity techniques based on clustering in the fingerprint space and, at the same time, generalize the existing scaffold-based penalties into a comprehensive modular system.

Several techniques have been developed to enforce diversity in reinforcement learning for molecular generation. One promising approach is to introduce a diversity penalty on the rewards of newly generated molecules, which discourages the agent from generating similar molecules repeatedly. Formally, this penalty is a function *w*(*A*) *∈* [0, 1] that modifies the reward *R*(*A*) of an active molecule *A* whose score exceeds a threshold *h*,

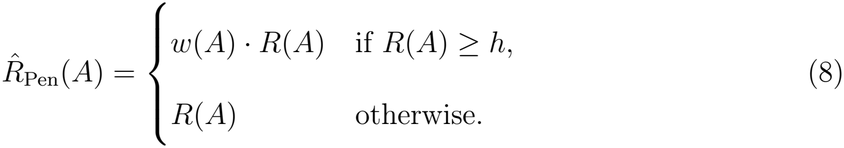

Effectively, certain scores are made artificially low so that they carry less weight in the update if the corresponding molecules are deemed to be too similar to structures that have already been seen, which encourages the agent to explore new areas of chemical space. The implementation therefore involves keeping a memory *M* of all the unique molecules generated so far, and evaluating diversity metrics on it on the fly.

#### The role of clustering

Defining this dynamic weight function *w*(*A*) is challenging. One has to be aware of the entire history of molecules seen so far to promote diversity and, at the same time, keep the computational cost low enough that the calculation can be reasonably integrated into every batch update.

The memory *M* itself can be implemented efficiently as a hash set, given that molecules are represented as canonical SMILES strings. Checking whether a molecule appeared in the past is then an *O*(1) lookup using the string representation as the hash key. If a molecule appears a second time, its score is set to zero, and the more expensive diversity calculations are skipped altogether.

The ideal weight function would optimize for low pairwise Tanimoto similarity and a high number of unique scaffolds, which are common diversity indicators used in practice. But when the memory grows to a size |*M*|, one quickly realizes that this approach is not computationally feasible. For each active batch *A* we would need *O*(|*A*| *·* |*M*|) comparisons to measure the pairwise similarity, and since the memory also grows by |*A*| molecules at every step, the total computation over *n* steps grows as *O*(*n*^2^).

A more promising approach is to keep a separate memory storing summary information about clusters of molecules. Most common clustering algorithms, such as *k*-means, rely on the Euclidean metric. Molecules, however, are naturally represented as annotated graphs or reduced to a string notation like SMILES, so traditional Euclidean clustering algorithms are not a natural fit. Using Bemis-Murcko scaffolds, one can formulate a simple structural clustering, which we discuss below. There is also a small number of specialized approaches, like Taylor-Butina, designed for binary fingerprints and the Tanimoto similarity, but with the same unfavorable *O*(|*M*|^2^) scaling.^29^ BitBIRCH was designed to fill this gap, clustering binary fingerprints with an *O*(|*M*|) scaling, ^39^ and we investigate below how to integrate it as a diversity penalty in the RL setting.

#### Scaffold-based penalties

By grouping molecules according to their Bemis-Murcko scaffolds,^20^ clusters of structurally similar molecules can be identified very easily. A penalty factor is then applied to the reward of molecules belonging to already well-represented scaffolds, encouraging the agent to explore new scaffolds. In practice, one keeps track of the scaffolds of the previously generated molecules, and of how often each scaffold has been generated, in a dictionary. When a new molecule with a score above the threshold *h* is generated, its scaffold is computed and checked against the memory, and a penalty is applied if it belongs to a scaffold that has been seen frequently. This lookup is very efficient, with just *O*(1) cost.

This idea was first introduced by Blaschke *et al*.^18^ and closely resembles traditional drug design workflows, where different core structures are investigated in parallel. It was shown to improve the number of unique predicted hits and the number of scaffolds drastically. We additionally implement the same mechanism over topological (graph-framework) scaffolds, which provide a coarser bucketing of the same type.

#### BitBIRCH penalty

Since BitBIRCH can iteratively cluster molecules based on their fingerprints and Tanimoto similarity, it provides a more flexible and potentially more effective way to enforce diversity than scaffold-based methods. The proposed method acts as a plug-and-play replacement for the scaffold-based penalty. Instead of checking the scaffold of a generated molecule, we check which BitBIRCH cluster it is assigned to and apply a penalty based on the occupancy of that cluster. Just as with the scaffold-based penalty, once a cluster reaches a certain occupancy, the reward of the molecules assigned to it is decreased. The number of clusters grows dynamically as new molecules are generated, which gives an adaptive and memory-efficient way of enforcing diversity. Because the assignment is made on the basis of the average Tanimoto similarity of the fingerprints, this penalty can encourage diversity beyond exact scaffold identity.^44^ And since only summary information is stored in the bit features, and not the full fingerprints, the approach is also very memory efficient and inherits the *O*(*N*) scaling of the clustering algorithm.^39^

#### Intrinsic rewards

Svensson *et al*.^21^ proposed to encourage diversity from the opposite direction, by *adding* an intrinsic reward based on the novelty of the generated molecules rather than subtracting from the reward of the repetitive ones. A novelty score is computed for molecules that surpass the scoring threshold *h* and added to the extrinsic reward,

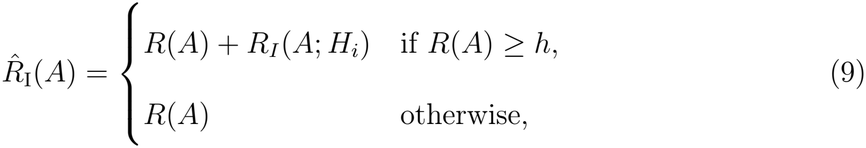

where *H*_*i*_ denotes the *i*th batch. The two mechanisms are complementary and, as we show below, their combination is what produces the best results.

#### Random network distillation (RND)

Random network distillation generates intrinsic rewards from the novelty of the states visited by the agent. It works by training a network to predict the output of a fixed, randomly initialized network. ^45^ In the context of molecular generation, each generated molecule is treated as a state, and the prediction error is used as a measure of novelty: for molecules resembling those the agent has seen frequently, the prediction network reproduces the random target accurately, giving a low intrinsic reward, whereas for genuinely novel structures the error is larger and the bonus is correspondingly higher.

Following Svensson *et al*.,^21^ both the target and the prediction networks use the same architecture as the prior. The target network *π*_*f*_ is initialized randomly, while the prediction network 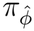 is initialized with the pre-trained weights of the prior and trained for one epoch per batch on the high-scoring molecules. The log-likelihoods of a generated molecule under both networks are

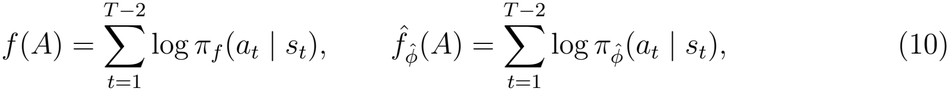

and the novelty is measured as their squared difference,

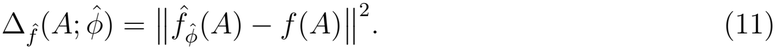

For a batch *H*_*i*_ the intrinsic reward is min–max normalized to [0, 1] before being added to the extrinsic reward,

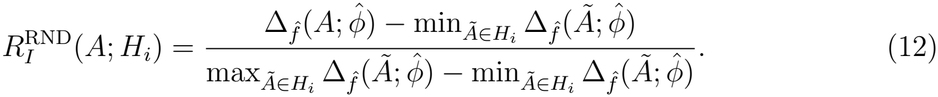

Notice that RND is representation-agnostic, measuring novelty in the space of the sequences themselves, and knows nothing about scaffolds or fingerprints. This will turn out to be an advantage when it is paired with a penalty that does.

#### Information entropy

A second intrinsic reward ^21^ measures how unexpected a molecule is given the bucket it is assigned to, under the reasoning that rare structures carry more information and are more valuable for exploration. With *N* [*S*_*A*_] the number of active molecules in memory sharing the bucket *S*_*A*_ of molecule *A*, and *S* the set of unique buckets,

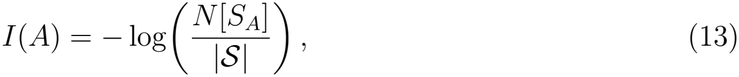

which is again min–max normalized over the batch,

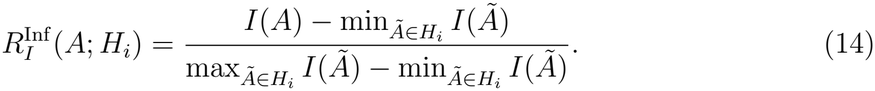

In the original formulation, the buckets are BM scaffolds, and this approach was reported to generate substantially more scaffolds and topological scaffolds on both GSK3*β* and JNK3 tasks.^21^ In our implementation, the buckets are whatever the chosen diversity filter returns, so the same intrinsic reward can be computed over BitBIRCH clusters.

### 2.4 Modular architecture

The components described above are independent of each other: how chemical space is partitioned, how crowding is translated into a penalty, and whether novelty is additionally rewarded are three separate decisions. We have implemented them as three interchangeable modules (Figure 1), which makes it possible to combine them freely and, just as importantly, to attribute any observed effect to the right ingredient.

**Figure 1:**
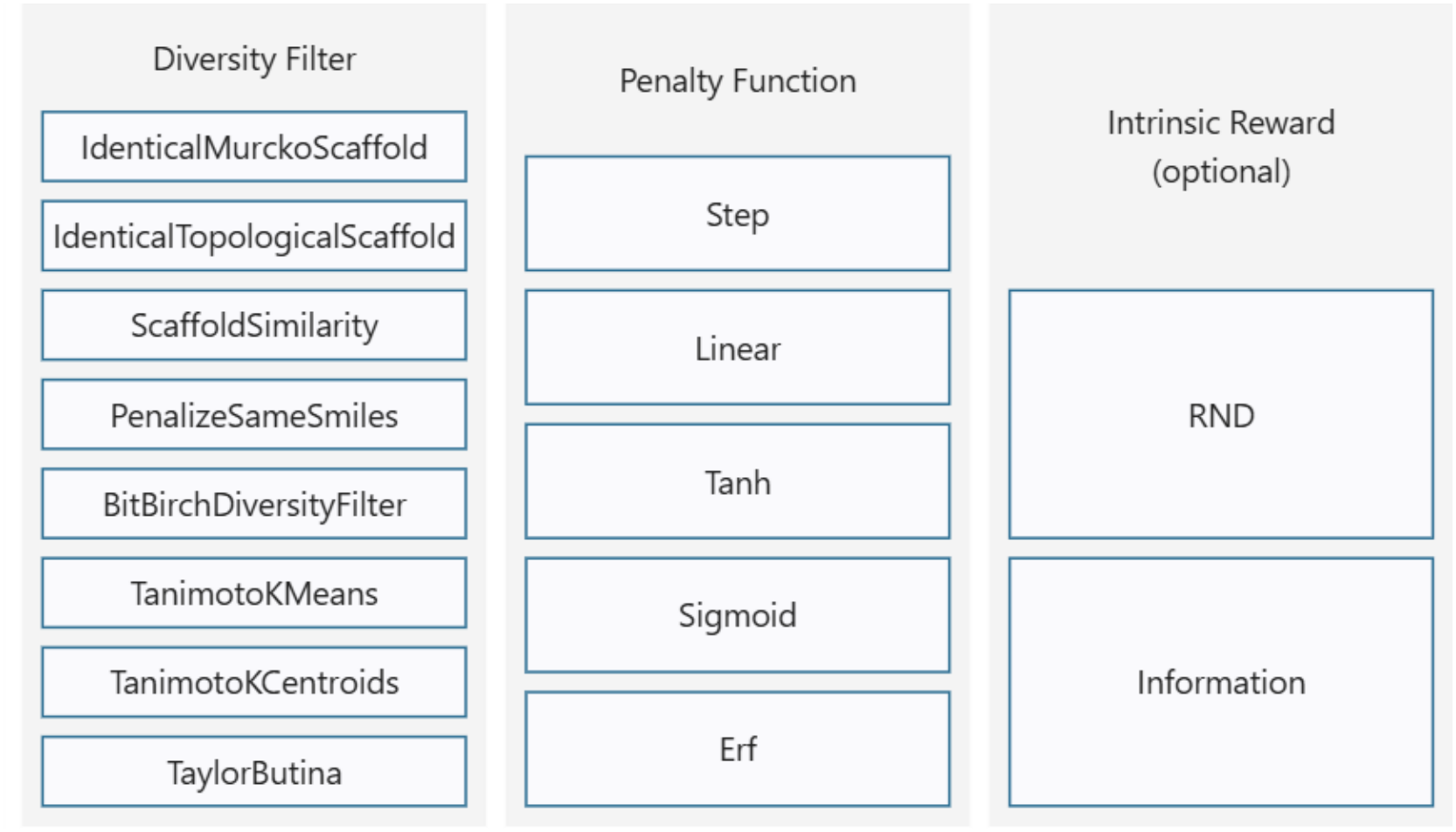
Modular architecture for diversity penalties and intrinsic rewards. Any diversity filter (left) can be combined with any penalty function (center) and, optionally, with an intrinsic reward (right).

For every molecule in the active batch we compute a bucket utilization

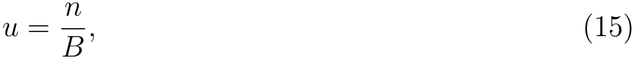

where *n* is the number of molecules in memory assigned to the same cluster or scaffold and *B* is a configurable maximum occupancy. The penalty function *p*(*u*) then determines how this utilization is translated into the multiplicative factor *w*(*A*) of eq 8. We consider five shapes (Figure 2): a hard step,

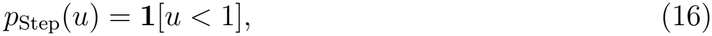

which reproduces the behavior of the original scaffold filter,^18^ and four soft alternatives,

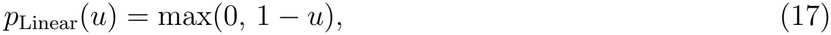

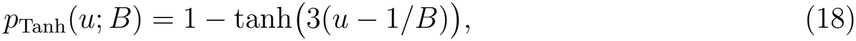

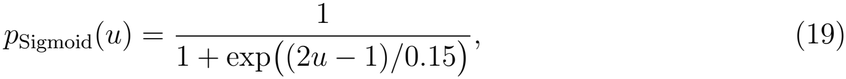

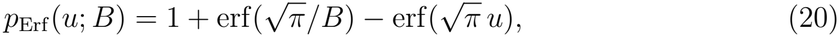

which start discounting the reward as soon as a bucket begins to fill instead of waiting for it to be full. The step function is maximally permissive. A bucket can be populated up to *B* members at full reward and is then switched off abruptly. The *tanh* shape is at the other extreme, applying pressure from the very first repeat. As will become clear in the Results, this choice has a larger effect on the outcome than one might expect.

**Figure 2:**
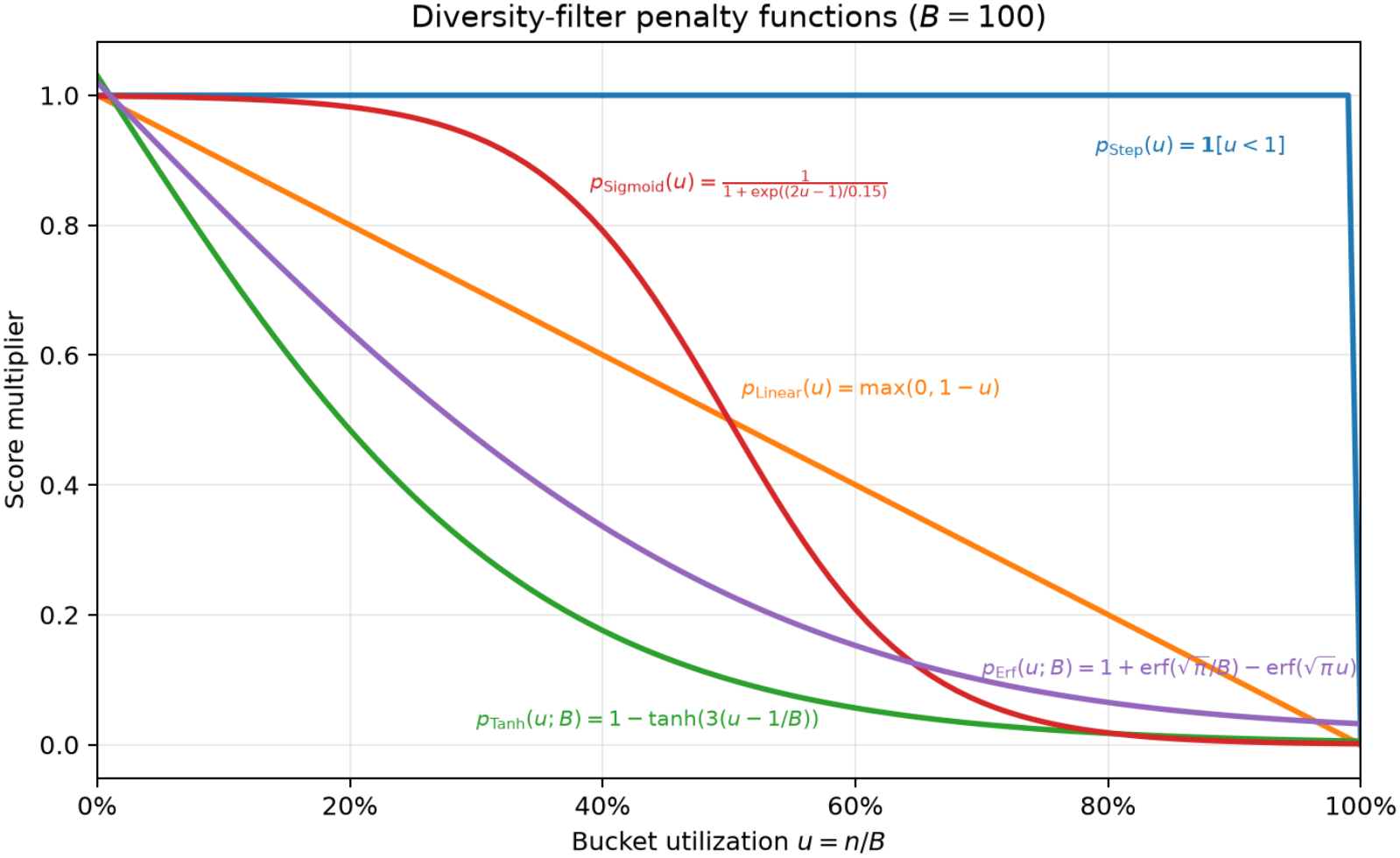
Penalty functions available in the framework, as a function of the bucket utilization *u* = *n/B* (shown for *B* = 100). The step function is a hard penalty, while the sigmoid, linear, *tanh* and erf functions are soft penalties that grow smoothly as the occupancy of a cluster increases.

### 2.5 Computational details

#### Models and scoring

For the prior we use the pre-trained RNN of Olivecrona *et al*.,^7^ trained on ChEMBL and able to generate valid SMILES over a vast region of chemical space. To assess performance in a realistic drug discovery context we score with oracles from the Therapeutics Data Commons (TDC) benchmarks:^43^ the dopamine type 2 receptor (DRD2), c-Jun N-terminal kinase 3 (JNK3), and glycogen synthase kinase 3 beta (GSK3*β*). Each oracle is combined in equal measure with the quantitative estimate of drug-likeness (QED),^46^ so the total score is 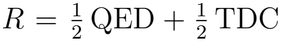, as in previous work.^14,21,47^ Molecules are generated in batches of 128, and the agent is trained for 3000 steps, which allows the long-term behavior of each method to be observed while keeping the computational cost manageable. All diversity penalties use a threshold of *h* = 0.5, that is, the total score has to exceed 0.5 for a molecule to count as active and to be subject to the diversity machinery. Every condition was run 20 times with different random seeds.

#### Diversity filters

Unless stated otherwise, BitBIRCH filters use 2048-bit RDKit fingerprints^48^ with the diameter merge criterion and a similarity threshold of 0.65, a value that has been shown to give robust partitions across fingerprint types in previous studies.^37,39^ The dependence on this choice, and on the fingerprint itself, is examined explicitly in Section 3.5, where we scan merge thresholds from 0.25 to 0.65 for RDKit fingerprints and from 0.1 to 0.3 for 2048-bit ECFP4 fingerprints.^44^ Those scans use the hard step penalty and 2000 training steps to ensure that changes in clustering resolution do not obscure the impact of the penalty shape.

#### Metrics

Our primary measure of quality is the number of unique molecules predicted to be active (*hits*), since it captures both the ability of the agent to generate desirable molecules and to avoid repeating itself. This metric alone, however, says nothing about how far apart those molecules are, so we also report *diverse hits*, defined through the #Circles construction^23^ as the maximum number of non-overlapping circles of a given similarity radius that can be drawn around the unique hits in fingerprint space, following Renz *et al*.^17^ This is a more demanding and more informative measure, as it rewards an agent only when it finds hits that are genuinely different from the ones it already has. We additionally track the number of unique Bemis-Murcko and topological scaffolds, which are the standard structural diversity readouts in this literature,^18,21^ and the number of BitBIRCH clusters populated by the hits, which is a fingerprint-space analogue of the scaffold count. To monitor the cost of diversity, we follow the mean batch score and the top-*k* scores over the course of training, mirroring the normal use case in drug design where a reduced set of top candidates is carried forward, as well as the QED component separately, the fraction of duplicated SMILES per batch, and the wall time and memory footprint of the diversity filter itself.

## 3 Results and Discussion

Throughout this section, we compare the *baseline* agent, with no diversity enhancement, against two families of methods. On one side, the scaffold-based state of the art of Svensson *et al*.:^14,21^ the plain scaffold filter (*scaffold*), the *tanh*-penalized scaffold filter combined with the RND intrinsic reward (*tanh RND scaffold*), and the same filter combined with the information entropy reward (*tanh Information scaffold*). On the other side, the methods proposed here are the raw BitBIRCH penalty with a hard step function (*BitBIRCH*), the soft *tanh* BitBIRCH penalty (*tanh BitBIRCH*), and the soft *tanh* BitBIRCH penalty with the RND bonus (*tanh RND BitBIRCH*). All results are averaged over 20 independent runs per condition for all three targets.

### 3.1 Finding more hits, and more different hits

The first question is whether penalizing in fingerprint space has any impact whatsoever. For DRD2 (Figure 3, left) the answer is clear: every diversity method accumulates unique hits roughly linearly over the whole run, while the baseline curve bends over after a few hundred steps and ends up with less than half as many hits. This is the hallmark of mode collapse. The baseline is not failing to find good molecules (as we show below, it is the method that reaches the *highest* oracle scores) it is failing to find *new* ones, because it keeps resampling structures that are already in its memory and that are therefore discarded as duplicates.

**Figure 3:**
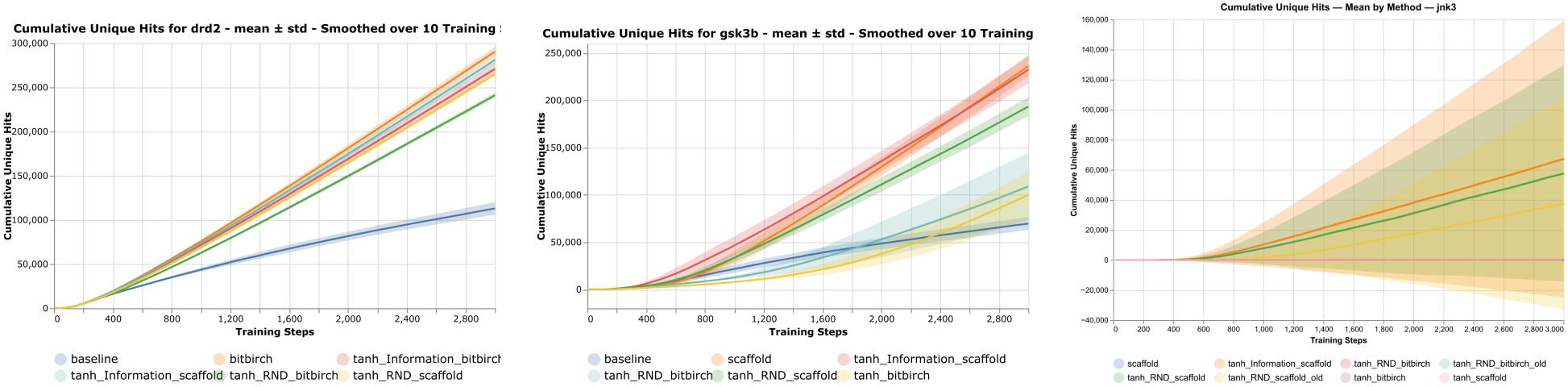
Cumulative unique hits (score *>* 0.5), averaged over 20 independent runs and smoothed over 10 training steps; the shaded area is the standard deviation across runs. Left to right: DRD2, GSK3*β*, JNK3. Higher is better.

The diverse-hits metric (Figure 4) is even more informative. For DRD2, the baseline is actually ahead of everything else for the first *∼*400 steps. At the beginning of a run, exploiting the first good region found is the fastest way to accumulate new chemistry. But it saturates at around 240 diverse hits and essentially stops there, whereas the diversity methods keep going for the full 3000 steps. The best of them, the *tanh* RND BitBIRCH combination, ends roughly five times higher than the baseline and about 20% above the best scaffold-based alternative. Importantly, the two mechanisms are doing different jobs: the plain BitBIRCH penalty and the scaffold-based methods with intrinsic rewards end up in the same region (*∼*600-700), and it is only their *combination* that reaches *∼*1200. The penalty tells the agent where *not* to go that is chemically relevant; the RND bonus favors going somewhere it has never been, in a space where novelty is measured over the sequences themselves. Critically, neither signal subsumes the other.

**Figure 4:**
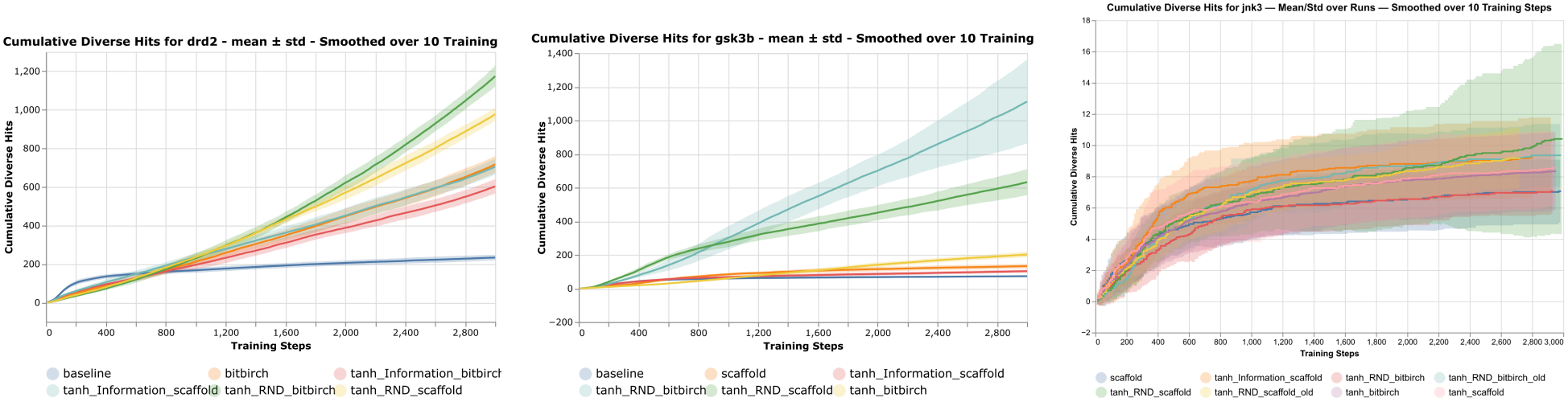
Cumulative diverse hits, measured with the #Circles construction,^17^ averaged over 20 independent runs and smoothed over 10 training steps. Left to right: DRD2, GSK3*β*, JNK3. Note the drastically different vertical scales. Higher is better.

GSK3*β* reproduces the same qualitative picture with an even larger margin. The baseline plateaus at fewer than 100 diverse hits; the scaffold filter and the information-entropy variant barely improve on this, and the two RND combinations clearly separate from the rest. *tanh* RND BitBIRCH reaches *∼*1100 diverse hits, nearly twice as many as *tanh* RND scaffold (*∼*630) and more than an order of magnitude above the baseline. It is worth noting that this happens even though the scaffold-based methods generate many more unique hits overall (Figure 3, center). Note that raw productivity and chemical coverage are not the same quantity, and optimizing one does not guarantee the other.

JNK3 behaves in a markedly different way. Here every method struggles. Diverse hits remain in the range of 7-10 for all conditions, with error bands that overlap almost completely (Figure 4, right), so none of them find anything that could reasonably be called a diverse set of actives. The scaffold methods with intrinsic rewards do reach very high JNK3 scores in individual runs, but the run-to-run variance is large, and the behavior is not reliable. The most natural reading is that the high-scoring predictions lie outside the domain in which the JNK3 oracle was trained, and are therefore not trustworthy. This coincides with the observation of Medina *et al*.^47^ that this particular oracle is hard to optimize with the REINVENT prior. These results are a reminder that the effectiveness of any diversity mechanism is bounded by the oracle: if the reward landscape contains a single narrow spike, no amount of penalization will find alternatives that are not there.

### 3.2 Scaffold counts and their perils

When diversity is measured with scaffolds (Figures 5 and 6), the ranking changes. As expected, the scaffold-based methods come out on top, with *tanh* Information scaffold leading on DRD2 with *∼*2.6*×*10^5^ unique BM scaffolds against *∼*1.9*×*10^5^ for *tanh* RND BitBIRCH, and a similar ordering for topological scaffolds.

**Figure 5:**
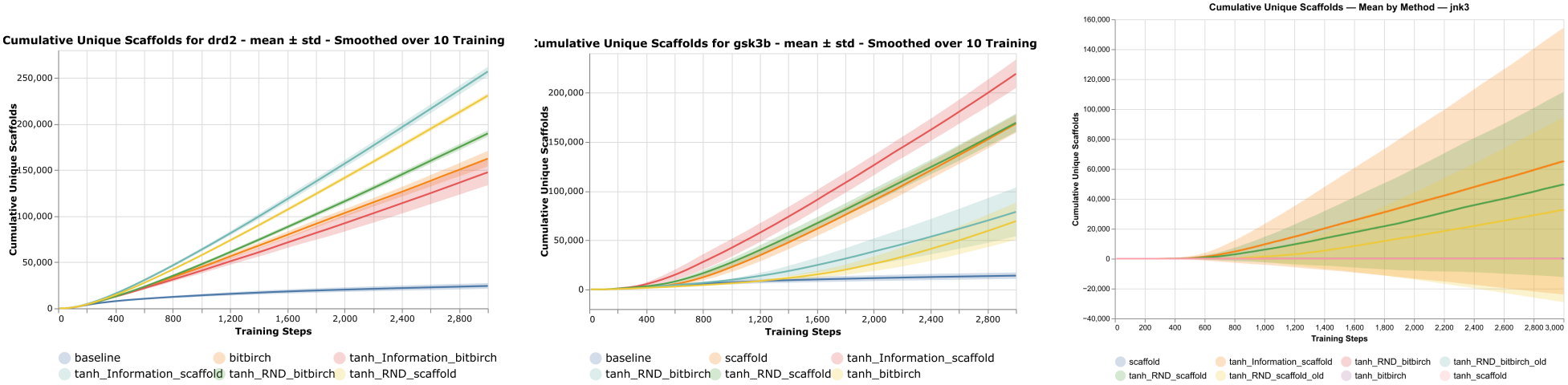
Cumulative unique Bemis–Murcko scaffolds, averaged over 20 independent runs and smoothed over 10 training steps. Left to right: DRD2, GSK3*β*, JNK3.

**Figure 6:**
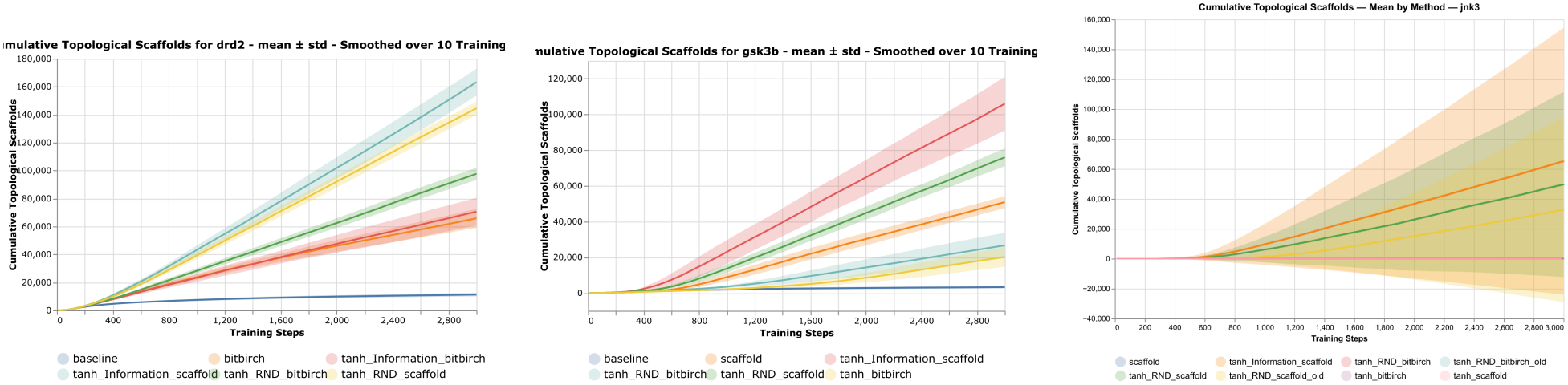
Cumulative unique topological scaffolds, averaged over 20 independent runs and smoothed over 10 training steps. Left to right: DRD2, GSK3*β*, JNK3.

Each filter is, by construction, best at the metric it optimizes. A penalty defined over scaffold buckets applies maximal bias to produce new scaffolds, and it duly does so; a penalty defined over fingerprint clusters applies pressure to populate new regions of fingerprint space, and it excels at that. The question is which of the two is a better proxy for the needs of a project. Here the combination of Figures 4 and 5 is very illustrative. On GSK3*β*, the *tanh* Information scaffold filter produces the largest number of unique scaffolds *and* the smallest number of diverse hits. That is, it generates many formally distinct scaffolds whose fingerprints are nevertheless very close to one another. Taking scaffold counts alone as a diversity measure is therefore misleading, something that, while not a new finding, is often ignored in multiple applications.

On the other hand, the #Circles diverse-hits metric is itself fingerprint-based, so it is closer in spirit to what the BitBIRCH penalty optimizes than to what the scaffold filter optimizes. The comparison is thus not perfectly symmetric. Note that the penalty operates on the *occupancy of clusters*, not on the pairwise distances that enter #Circles, and nothing in the objective rewards spreading the hits out within a cluster. Second, and more directly, the number of BitBIRCH clusters populated by the hits is also higher for the BitBIRCH filters than for the scaffold filters even when the latter generate more scaffolds (see Section 3.5), so the two fingerprint-based readouts agree with each other while disagreeing with the scaffold count. We interpret this as if scaffolds and fingerprints resolve different problems, and that the structural novelty reported by a scaffold count is, on its own, a weak guarantee of chemical novelty.

### 3.3 The price of diversity

The diversity gains come at a cost. For DRD2 the soft *tanh* BitBIRCH method consistently shows the lowest average oracle score (Figure 7), and the trade-off is most evident for GSK3*β*, where the *tanh* BitBIRCH agent settles at a markedly lower average score than all the other methods while maintaining its high number of diverse hits and populated clusters. A comparable final score is often reached eventually, but only after 1000-2000 steps instead of the 200-400 the baseline needs. This behavior is expected for a method that deliberately discounts the reward of the molecules the agent is currently best at making, while the agent is being asked to keep paying an exploration tax.

**Figure 7:**
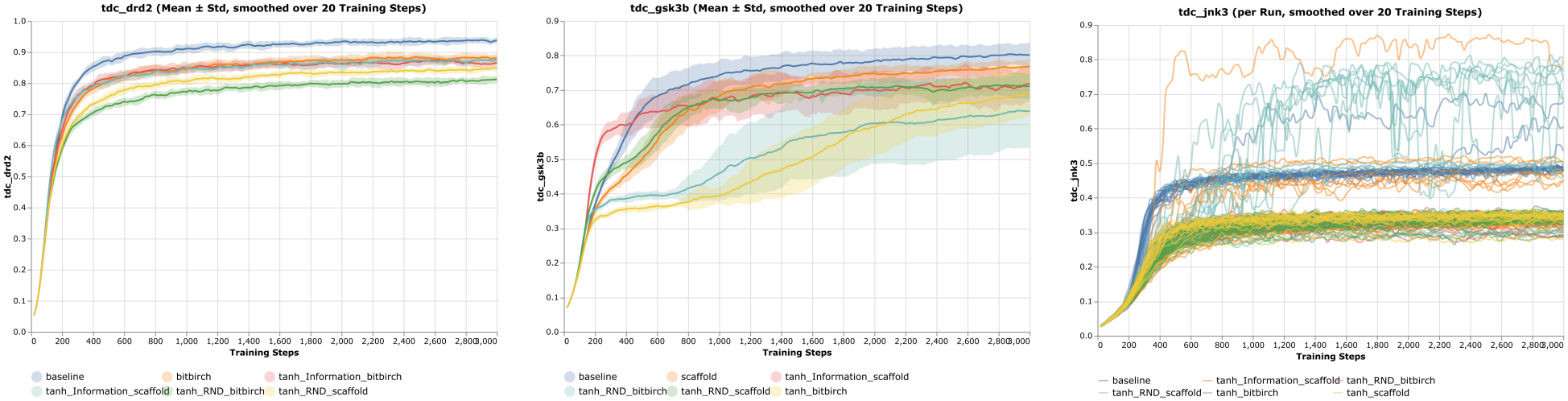
Oracle score per batch, with a rolling window of 20 steps, across 20 independent runs. Left to right: DRD2, GSK3*β*, JNK3.

Importantly, the magnitude of the diversity tax is controlled by the penalty shape. The hard step penalty, which only intervenes when a bucket is already full, barely affects the score trajectories, while the *tanh* shape, which starts discounting from the first repeat, produces the largest drop. A practitioner can therefore pick a point on this curve rather than accept a fixed one. Note as well that the loss is confined to the oracle component. The QED part of the score (Figure 8) remains essentially flat across all methods and all targets, so the agents are not increasing diversity by generating less drug-like structures; they increase it by accepting molecules the oracle likes somewhat less, which, given how imperfect these oracles are, is a reasonable trade. For JNK3, Figure 7 also shows that the scaffold methods with intrinsic rewards can reach very high scores in individual runs while QED again remains stable; it is the run-to-run variance, and not the peak performance, that makes them unreliable on this target.

**Figure 8:**
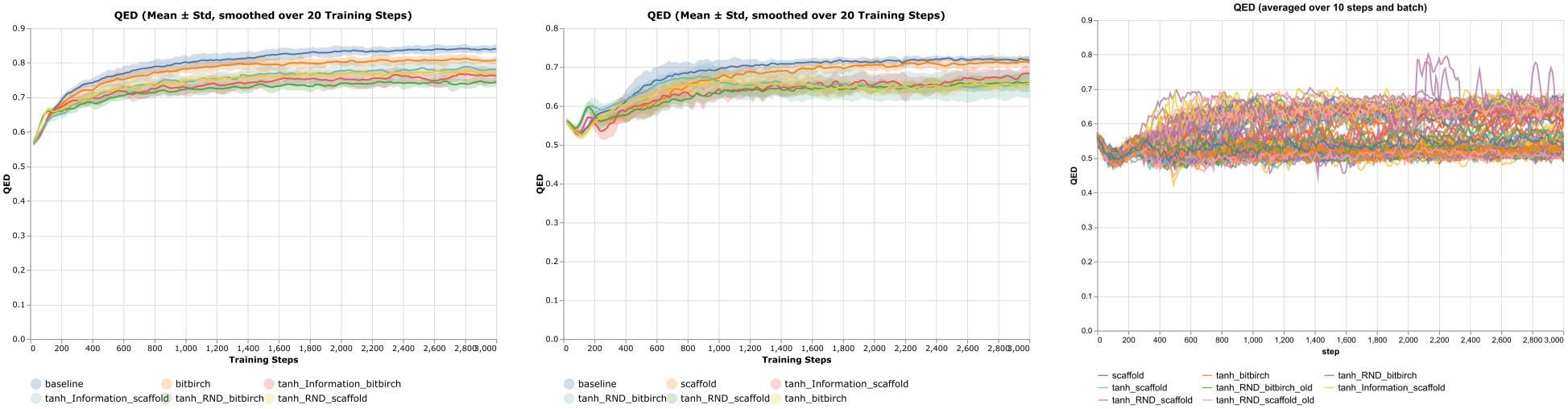
QED component of the score, averaged per batch with a rolling window of 20 steps, across 20 independent runs. Left to right: DRD2, GSK3*β*, JNK3.

### 3.4 Distribution in chemical space

Aggregate counts paint a powerful but very coarse picture, so it is useful to look at where in chemical space the hits are. Figures 9 and 10 show PCA and *t*-SNE projections of the JNK3 hits, colored by method. The baseline clusters tightly in a small region, precisely as the hit and diverse-hit counts anticipated. More interesting is the behavior of the two scaffold-based intrinsic-reward methods. They form distinct clusters, well separated from every other method *and* from the baseline. The additional random exploration allows them to reach high-scoring regions that the other methods never visit, which is a critical strength. But those clusters are very tight, so they do not find a diverse set of hits once they get there, which is consistent with their low diverse-hit and cluster counts. BitBIRCH, in contrast, spreads its hits broadly over the shared manifold.

**Figure 9:**
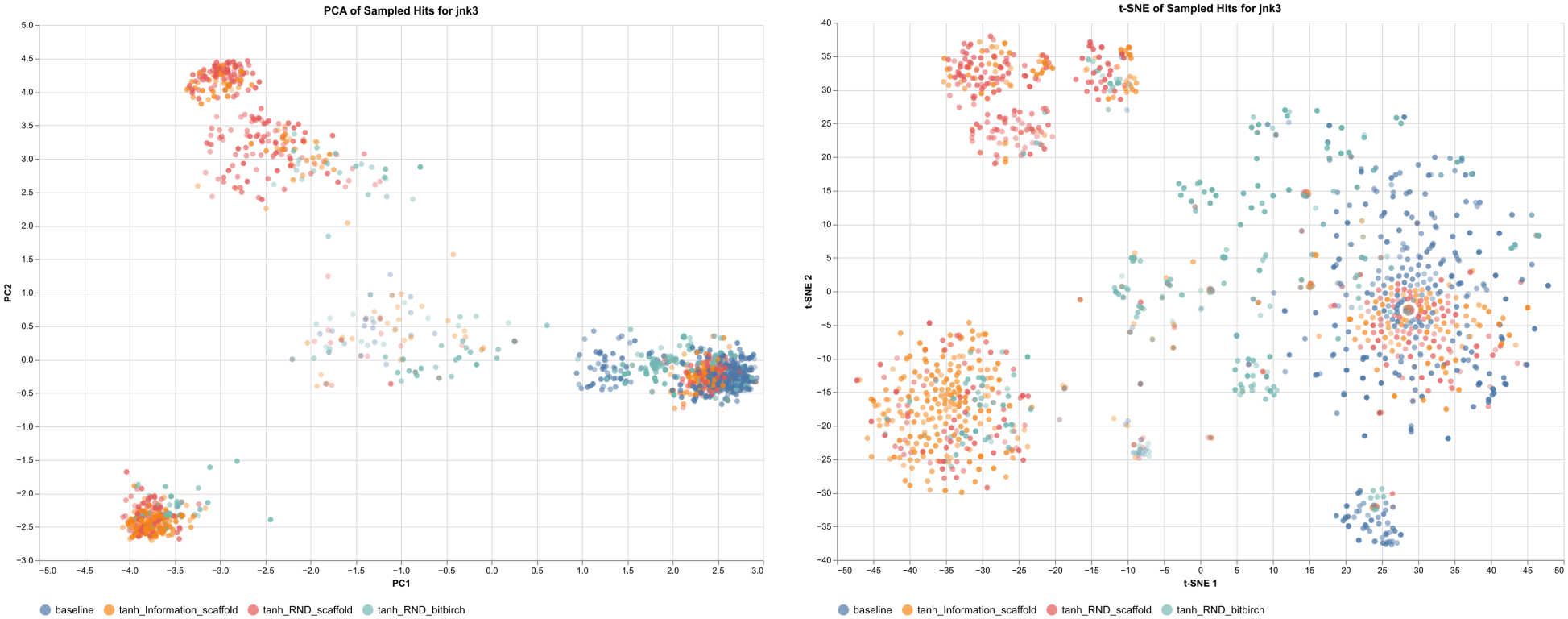
JNK3: PCA (left) and *t*-SNE (right) projections of the fingerprints of the hits, colored by method.

**Figure 10:**
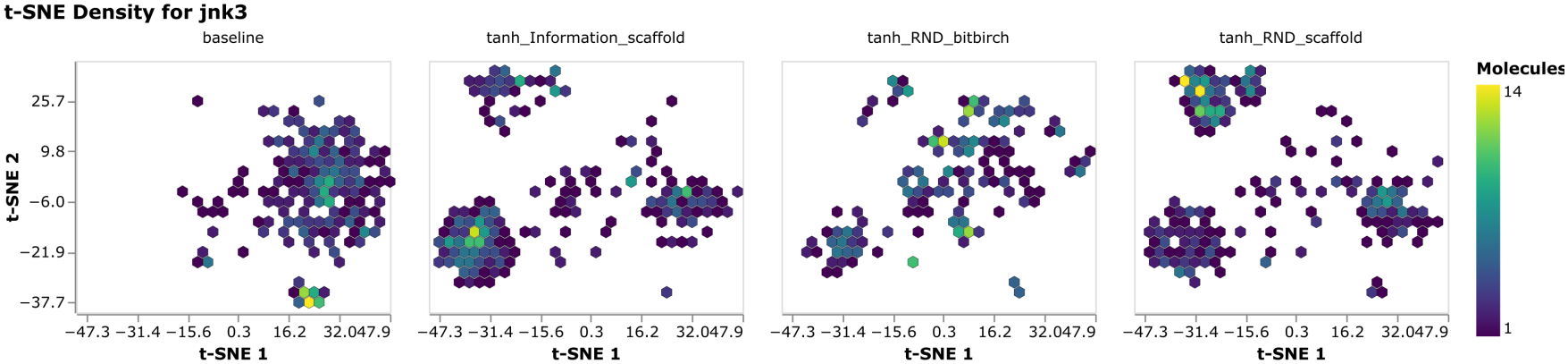
JNK3: density of hits in the *t*-SNE projection, resolved by method. The scaffold-based methods concentrate in specific regions, while BitBIRCH spreads more broadly over the shared manifold.

The two behaviors are complementary rather than competing, and this is why we hypothesize their combination works so well. We note in passing that these projections should be read with the usual caution. Non-linear embeddings of fingerprint space distort neighborhoods substantially, and clustering in the original space before projecting is a more faithful way of looking at these data.^38^ The qualitative separation seen here is robust, but the apparent distances between clusters are not quantitative, and should be evaluated carefully.

### 3.5 Fingerprints and threshold

In the BitBIRCH algorithm, the threshold dictates the minimum accepted average similarity of a cluster. Cluster occupation is used to calculate the diversity penalty; hence, it is important to study the effect of the threshold on the generated molecules. To characterize it, we ran two threshold scans. We used thresholds of 0.25, 0.35, 0.45, 0.55 and 0.65 with 2048-bit RDKit fingerprints, and 0.1, 0.2 and 0.3 with 2048-bit ECFP4 fingerprints. Note that Tanimoto threshold ranges are different between representations. In previous work,^49^ we identified that the threshold can be interpreted and defined from the average similarity and the standard deviation of similarities in a set; both can be calculated efficiently with the *i*SIMand *i*SIM-*σ* ^34^ framework. The similarity distributions vary with representation; typically, the average similarity of the same set of molecules is higher when RDKit fingerprints are used. RDKit has a higher on-bit density than ECFP4.^49^ The two ranges above therefore cover a comparable span of resolution for the two types of fingerprints.

We first noted that, within each representation, the outcome is remarkably insensitive to the threshold for both the count of diversity hits and oracle scores. In Figure 11, for DRD2 and GSK3*β*, the count of diverse hits follows almost the same trend across all thresholds. In Figure S1, we noticed the same behavior; there is no clear difference in the scoring across all thresholds. For JNK3, the results are not interpretable; as discussed in the previous sections, the scoring is unreliable for novel domains of chemical space outside the model’s applicability domain. Overall, the threshold parameter does not require careful tuning at the tested scale; the cumulative diverse hits and average scores remain similar within this range. This speaks for BitBIRCH’s ability to maintain similar chemical space partitions at different thresholds. ^39^ This is a practical advantage over non-linear exploration schemes whose hyperparameters must be re-optimized for every dataset, ^38^ relieving the user from the optimization of the threshold parameter. If there is any improvement in diversity, the intermediate values (0.45 for DRD2 and JNK3, 0.25 for GSK3*β*) are slightly ahead on cumulative diverse hits, which is what one would expect from a partition that is neither so tight that every molecule becomes its own cluster nor so loose that unrelated chemistry is lumped together. An important result to notice is that for DRD2 and GSK3*β*, the BitBirch diversity filter yields more diverse hits than the plain scaffold diversity filter, as it is evidenced in the last steps of Figure 11 and in the final cumulative results in Figure 12. This supports the visualizations included in the previous section, where BitBirch promoted the exploration of other areas of chemical space.

**Figure 11:**
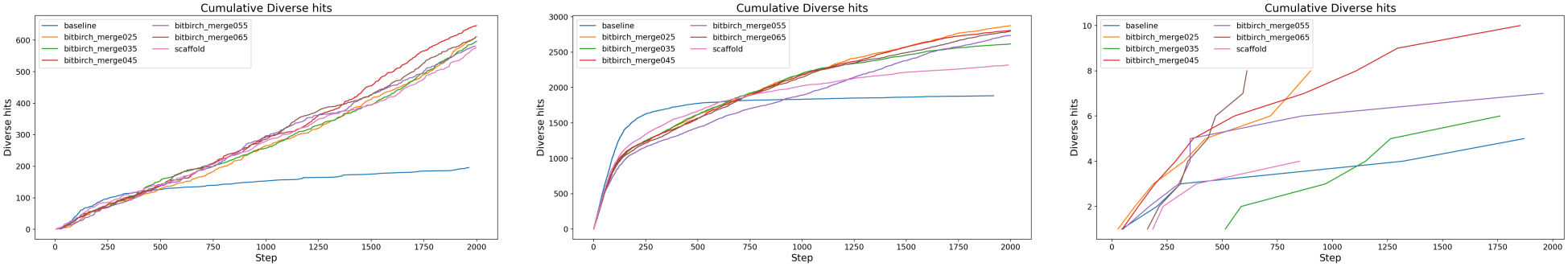
Cumulative diverse hits for the BitBIRCH merge-threshold scan with 2048-bit RDKit fingerprints, compared with the baseline and the scaffold filter. Left to right: DRD2, GSK3*β*, JNK3.

**Figure 12:**
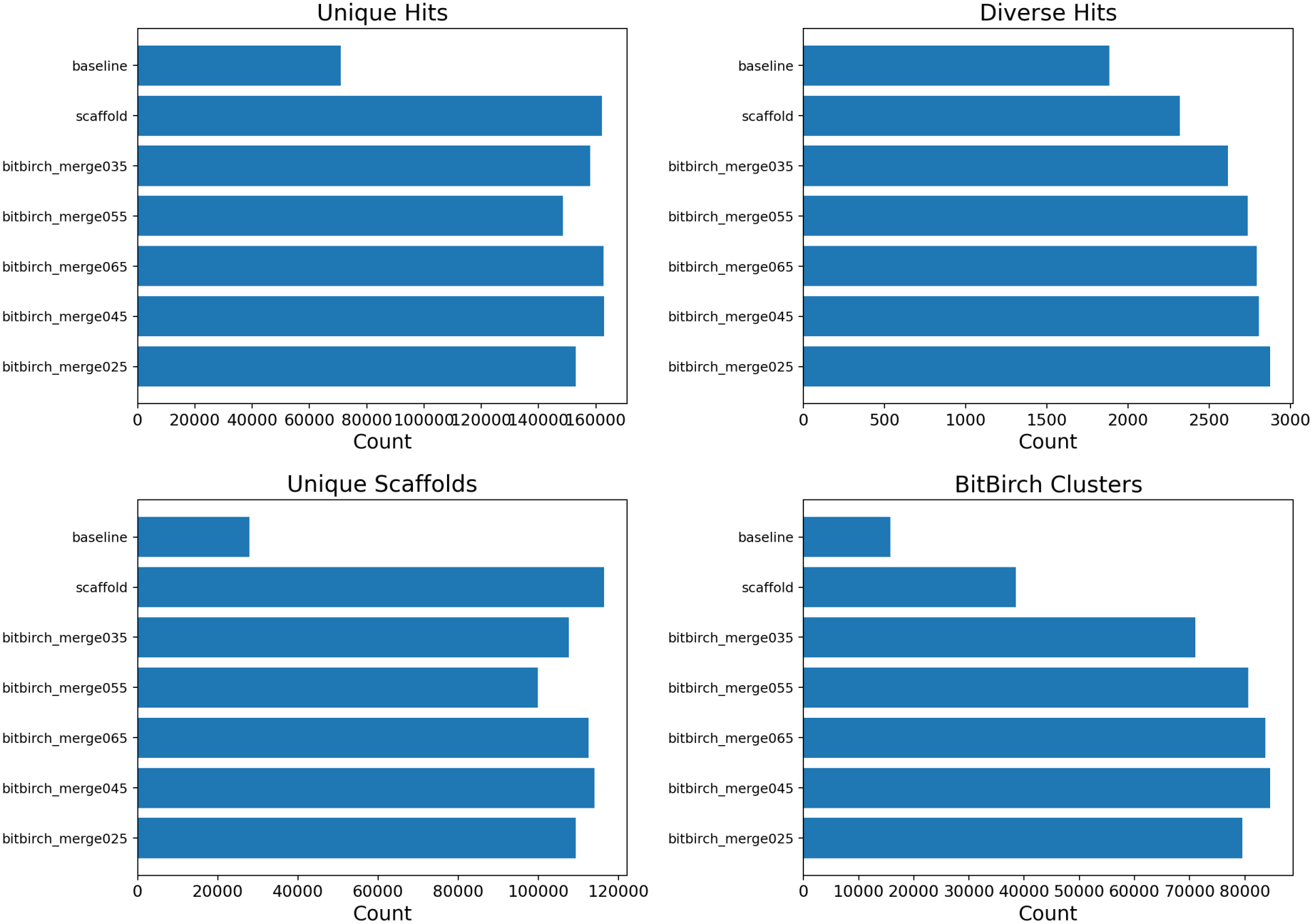
Summary of final diversity metrics after 2000 steps for the RDKit threshold scan on GSK3*β*: unique hits, diverse hits, unique Bemis–Murcko scaffolds, and number of populated BitBIRCH clusters. Equivalent plots for DRD2 and JNK3 are given in the Supporting Information.

Figure 12 shows a summary of diversity metrics for generated molecules for GSK3*β*. We see that the number of unique hits and scaffolds obtained with 0.65 and 0.45 thresholds is comparable to the unique hits obtained with the scaffold diversity. However, the number of diverse hits is higher for the BitBIRCH diversity filter at any threshold than for the scaffold filter. This result supports that even though BitBIRCH does not have direct scaffold information as input, it can yield both a high number of diverse new scaffolds (comparable to the scaffold filter) and a higher number of diverse hits. Similar trends are observed for the DRD2 threshold scan in Figure S2.

Figure 13 shows the results of the threshold scan with ECFP4 fingerprints. We again see that the count of diverse hits is pretty much insensitive to the tested thresholds, as the variation follows a very similar trend across all of them. In this case with ECFP4, the scaffold filter produces a higher number of diverse hits than any of the thresholds. This suggests that the diversity filter with RDKIT produces a higher number of diverse hits than with ECFP4.

**Figure 13:**
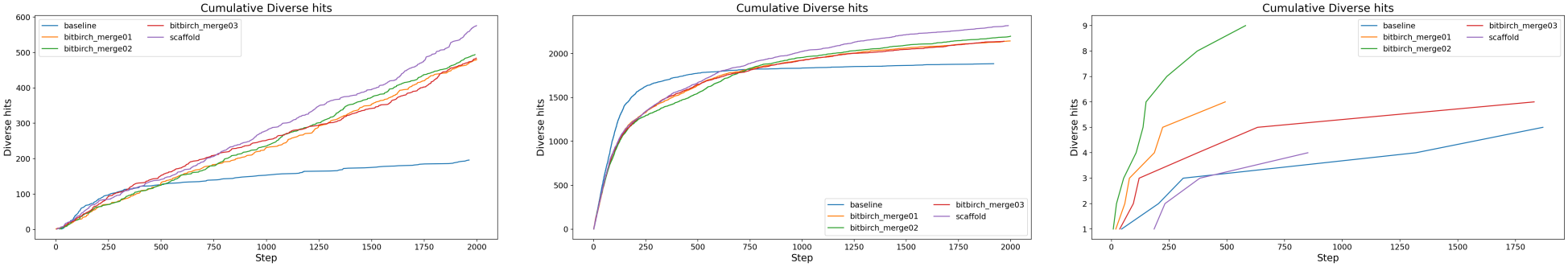
Cumulative diverse hits for the BitBIRCH merge-threshold scan with 2048-bit ECFP4 fingerprints. Left to right: DRD2, GSK3*β*, JNK3.

Switching the representation has a much larger effect than moving the threshold. With ECFP4 (Figures 13 and 14), the improvement over the baseline is preserved. Unique hits and scaffolds with the BitBirch filter are more than double those obtained with the baseline. However, the scaffold filter outperforms the BitBirch filter for unique scaffolds, diverse hits, and number of clusters; the opposite of what was observed with RDKit fingerprints.

**Figure 14:**
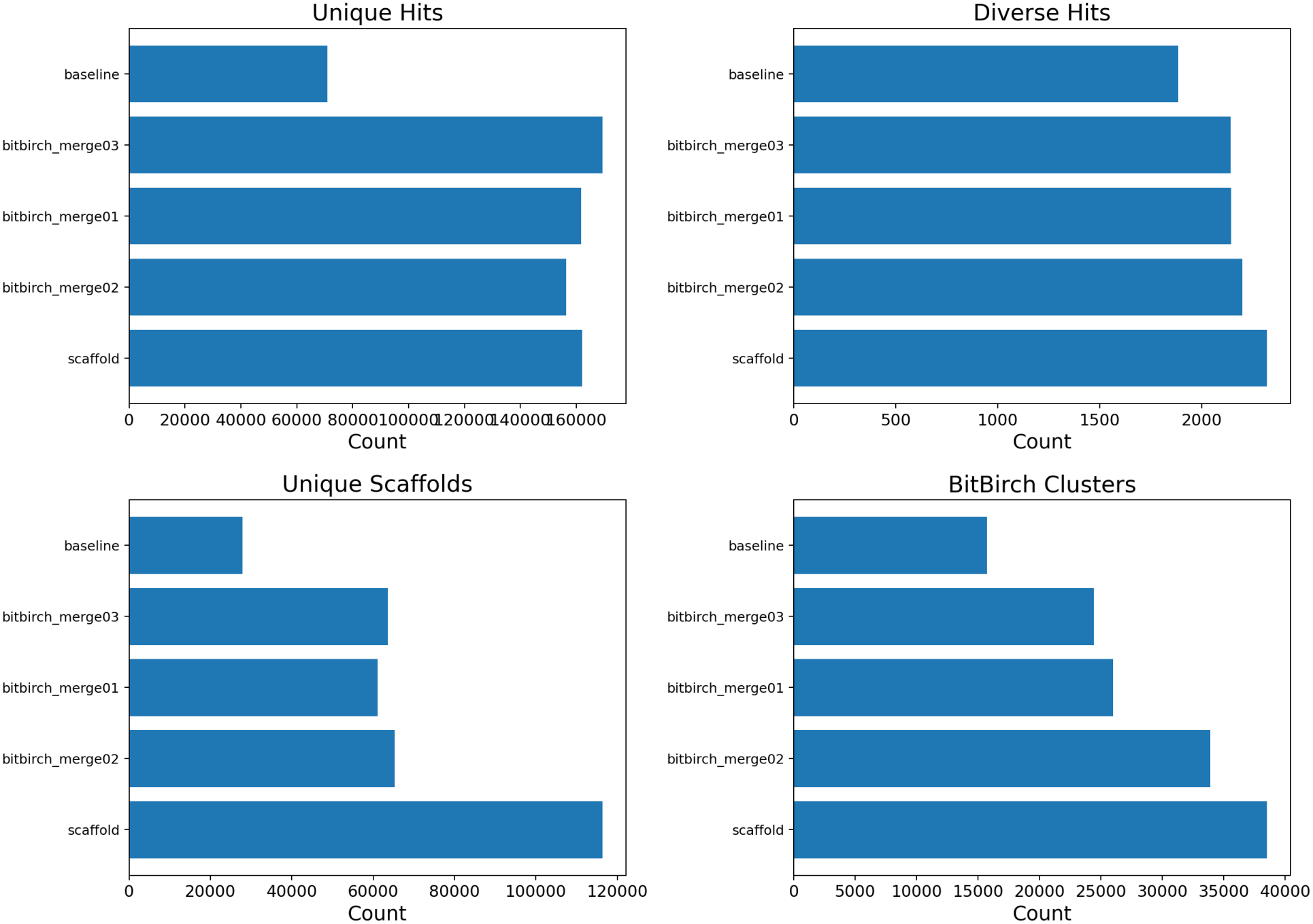
Summary of final diversity metrics after 2000 steps for the ECFP4 threshold scan on GSK3*β*.

The results indicate that the choice of molecular representation has a greater influence on scaffold hop identification than the selection of the similarity threshold. As observed in previous work,^49^ RDKit fingerprints exhibit a higher standard deviation in their pairwise similarity distributions. This broader distribution may provide greater discriminatory power between structurally distinct molecular clusters, whereas a narrower distribution, as observed with ECFP4, can compress similarity differences and make it more challenging to steer the generation of new scaffolds based on similarity alone.

Two caveats should be kept in mind. First, the #Circles metric is evaluated with a fixed representation throughout, independent of the one used inside the filter, but it remains a fingerprint-based measure, and we would not expect the ranking between RDKit and ECFP4 filters to be invariant to that choice. Second, these scans use the hard step penalty, which we have already seen is the mildest of the available shapes. With these in mind, the practical recommendation is simple: use RDKit fingerprints with a threshold anywhere in the 0.35-0.55 range, and do not spend effort tuning further.

### 3.6 Computational cost

Having argued that fingerprint-based diversity was previously ruled out on efficiency grounds, we should check that the problem is actually solved. Figure 15 shows the wall time spent inside the diversity filter per step, together with the total memory footprint of the run, for DRD2. The BitBIRCH filter is indistinguishable from the scaffold filter and from the baseline. In both cases, the time spent on the diversity machinery is a fraction of a second per step and is negligible compared with the generation and scoring steps. For reference, we also include a *k*-means filter operating on the same fingerprints, which requires *∼*13 s per call (two orders of magnitude more) and would dominate the run. The memory footprint is equally encouraging. All alternatives lie in the 6.5-7.3 GB range, with the differences between them dominated by the networks and the SMILES memory rather than by the filter. This is a direct consequence of the bit-feature representation. A BitBIRCH cluster costs the same to store whether it holds ten molecules or a million, so the clustering memory grows with the number of *clusters* and not with the number of molecules. ^39,42^ Over a 3000-step run, the agent generates close to 4 *×* 10^5^ molecules; computing a full similarity matrix over that memory would require *∼*10^11^ comparisons, but thanks to *iSIM* this is not required now.

**Figure 15:**
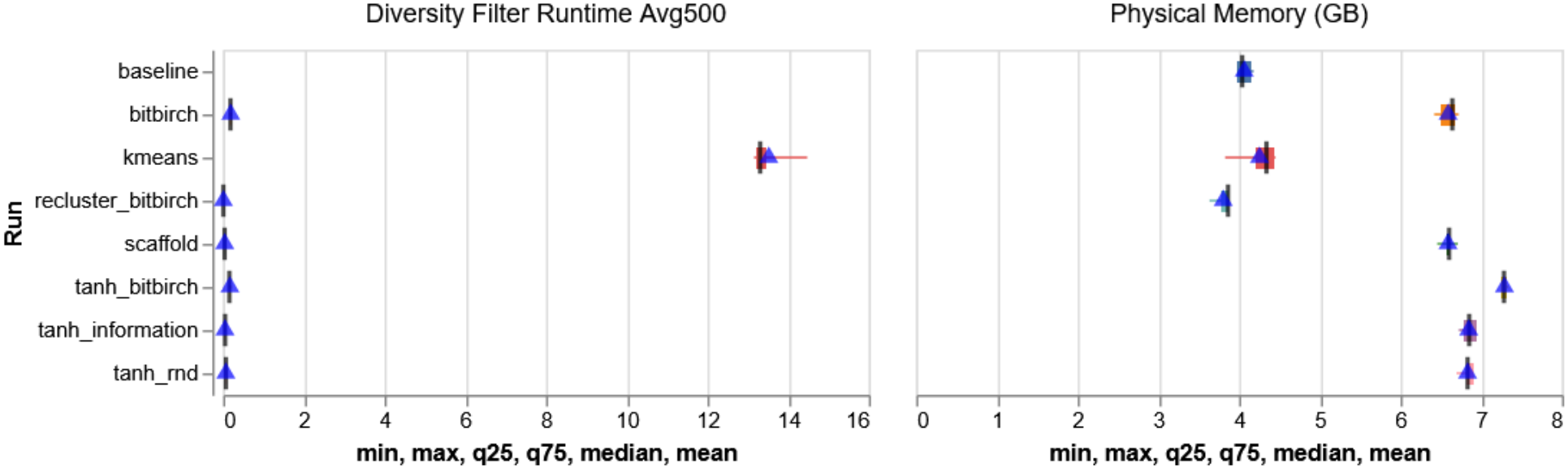
Wall time of the diversity filter per training step (left) and total physical memory (right) for the DRD2 runs, showing minimum, maximum, quartiles, median and mean over the first 500 steps.

## 4 Conclusions

Reinforcement learning agents for molecular design collapse onto narrow regions of chemical space because that is what their objective asks them to do. The standard way of fixing this is to penalize molecules that share a Bemis-Murcko scaffold with structures the agent has already produced, a choice that was dictated less by chemistry than by a simple counting argument: scaffolds are a hash-table lookup, whereas fingerprint similarity over the growing memory of a run is an *O*(*N* ^2^) calculation that nobody could afford inside a training loop. In this contribution, we have shown that this constraint no longer applies. The *iSIM* formalism reduces the average pairwise similarity of a set to a column-wise sum of its fingerprints, and BitBIRCH turns that into an online, linear-scaling clustering of the complete history of a run. The diversity of a generative agent can now be controlled directly in the space in which it is eventually judged.

We implemented this as a modular framework in which the partition of chemical space, the shape of the penalty, and the optional intrinsic reward are independent components, so that any combination can be built and, more importantly, so that the effect of each ingredient can be attributed. Over three TDC oracles and 20 independent runs per condition, the BitBIRCH penalty combined with a soft *tanh* shape and a random network distillation bonus produced the most diverse sets of high-scoring molecules: roughly five times the #Circles diverse hits of the unmodified agent on DRD2 and more than an order of magnitude on GSK3*β*, and in both cases comfortably ahead of the best scaffold-based alternative. The penalty and the intrinsic reward are complementary, with each alone recovering only about half of the effect. This can be easily understood since one acts on structural redundancy in fingerprint space and the other on novelty in sequence space.

We also noted that scaffold counts are a weak proxy for chemical diversity: the method that produced the largest number of unique scaffolds on GSK3*β* also produced the smallest number of diverse hits, that is, many formally distinct scaffolds whose fingerprints are almost indistinguishable. Reporting scaffold counts alone can make an agent look much more exploratory than it is. Additionally, diversity has a price, reflected in the oracle component of the score but, reassuringly, not in drug-likeness, and its magnitude is controlled by the penalty shape rather than being fixed by the method. Our tests also showed that the clustering threshold does not require intensive tuning: between 0.25 and 0.65 with RDKit fingerprints, every metric we tracked changed by at most a few percent. The representation, on the other hand, has a bigger impact, with RDKit fingerprints giving finer and more coherent partitions than ECFP4 at matched resolution and, correspondingly, better coverage.

It is important to remark that no diversity filter can ‘fix’ a bad oracle. On JNK3, every method failed to find more than a handful of genuinely distinct actives, and the methods that reported the highest scores were also the least reproducible across runs. We should keep in mind that diversity mechanisms redistribute the search, but they cannot create structure in a reward landscape that does not have any.

The modularity of our implementation opens the door to multiple potential improvements. For example, the framework already supports BitBIRCH refinement strategies (pruning, tolerance merging, reclustering of bit features) that improve partition quality at negligible cost,,^41,42^ and these have not been exploited here. The threshold is currently fixed for the whole run, but nothing prevents it from being annealed: starting coarse to spread the agent out and tightening as the run progresses is an obvious schedule to try. Since *iSIM* also gives access to the *variance* of the similarity distribution in linear time, ^34^ a threshold could even be set adaptively from the statistics of the molecules the agent is currently producing, rather than fixed *a priori*. More broadly, the same machinery applies to any generative pipeline that maintains a memory of what it has produced, and we expect the general lesson (that diversity should be enforced in the space in which it is measured) to hold beyond REINVENT. These remain future research directions to be pursued in an upcoming contribution.

## Acknowledgement

The authors thank the Molecular AI group at AstraZeneca for access to the REINVENT framework and for many useful discussions.

## Supporting Information Available

The following files are available free of charge.

- `si.pdf:` per-target summary statistics with run-to-run quantiles for all methods; QED trajectories and oracle-score violin plots; cumulative unique hits, unique and topological scaffolds, and mean batch scores for the fingerprint and threshold scans on all three targets; experience-replay ablation; additional chemical-space projections.

## Data and software availability

The diversity framework described here is implemented on top of REINVENT 4, ^9^ which is available at https://github.com/MolecularAI/REINVENT4. BitBIRCH is freely available at https://github.com/mqcomplab/bitbirch and its memory-efficient implementation, BitBIRCH-Lean, at https://github.com/mqcomplab/bblean. *i*SIM is available at https://github.com/mqcomplab/iSIM. The oracles used for scoring are distributed with the Therapeutics Data Commons package.^43^

## TOC Graphic

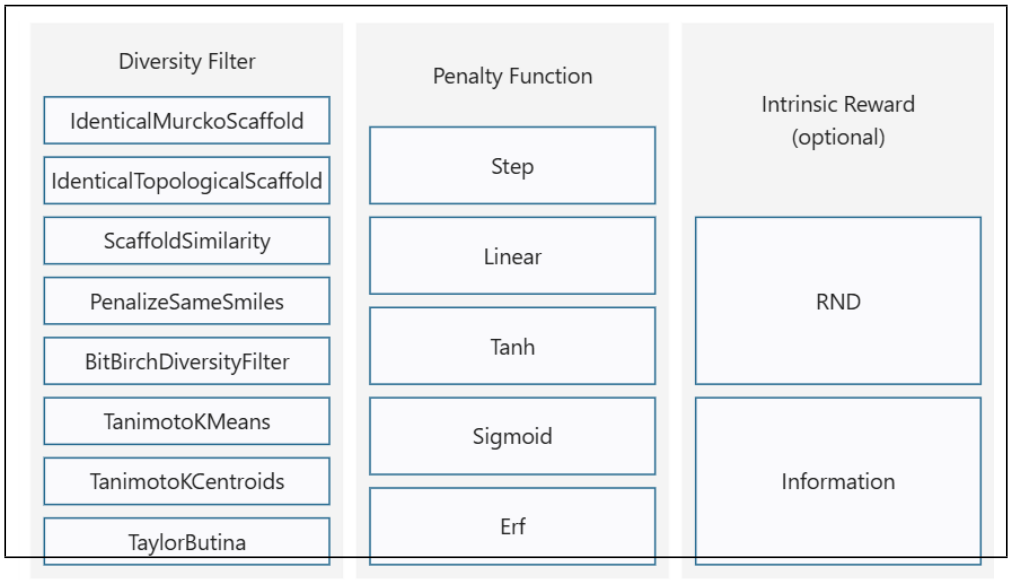

## Notes

### Competing Interest Statement

H.L. works at AstraZeneca

### Funding

- National Institutes of Health: R35GM150620

