## Supplementary Information for "Improving Generative Molecular Design with On-the-Fly Diversity Metrics"

E-mail: hannes.loffler@astrazeneca.com; morteza.chehreghani@chalmers.se; quintana@chem.ufl.edu


### Other tested penalty functions

### Thresholds for BitBirch diversity filter

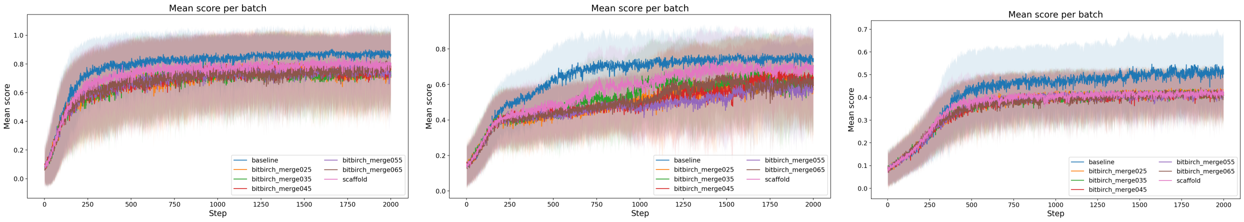



Figure S1: Average oracle scores for the three targets (from left to right: DRD2, GSK3$\beta$, JNK3) for the BitBIRCH diversity filter using RDKit fingerprints at different thresholds.

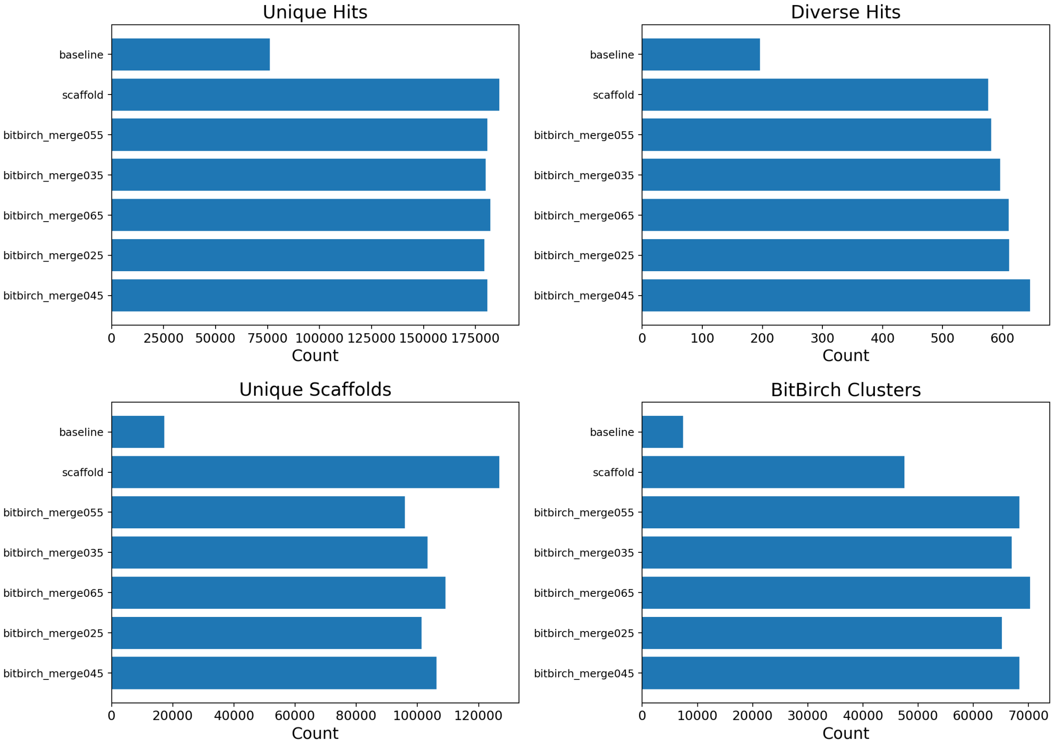



Figure S2: Summary of final diversity metrics after 2000 steps for the RDKit threshold scan on DRD2: unique hits, diverse hits, unique Bemis–Murcko scaffolds, and number of populated BitBIRCH clusters.

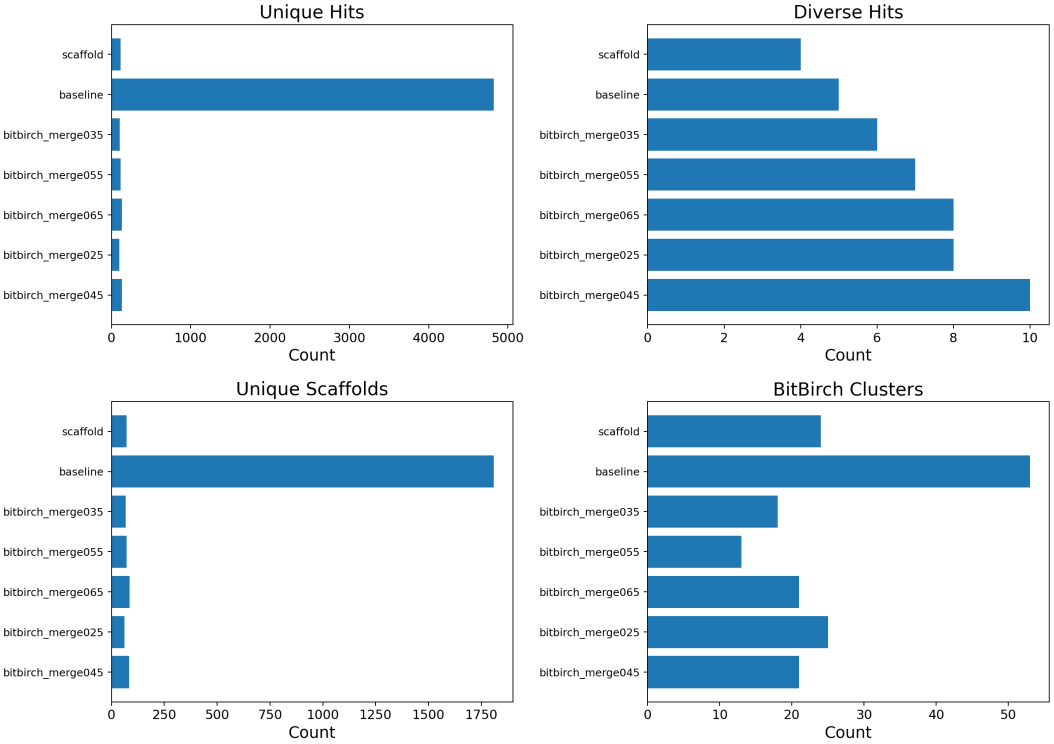


Figure S3: Summary of final diversity metrics after 2000 steps for the RDKit threshold scan on JNK3: unique hits, diverse hits, unique Bemis–Murcko scaffolds, and number of populated BitBIRCH clusters.

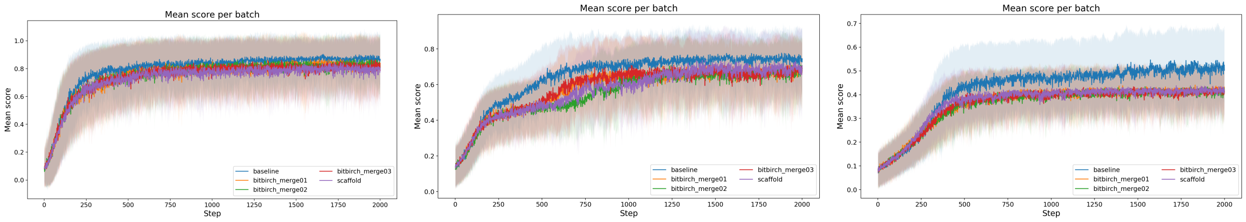


Figure S4: Average oracle scores for the three targets (from left to right: DRD2, GSK3$\beta$, JNK3) for the BitBIRCH diversity filter using ECFP4 fingerprints at different thresholds.

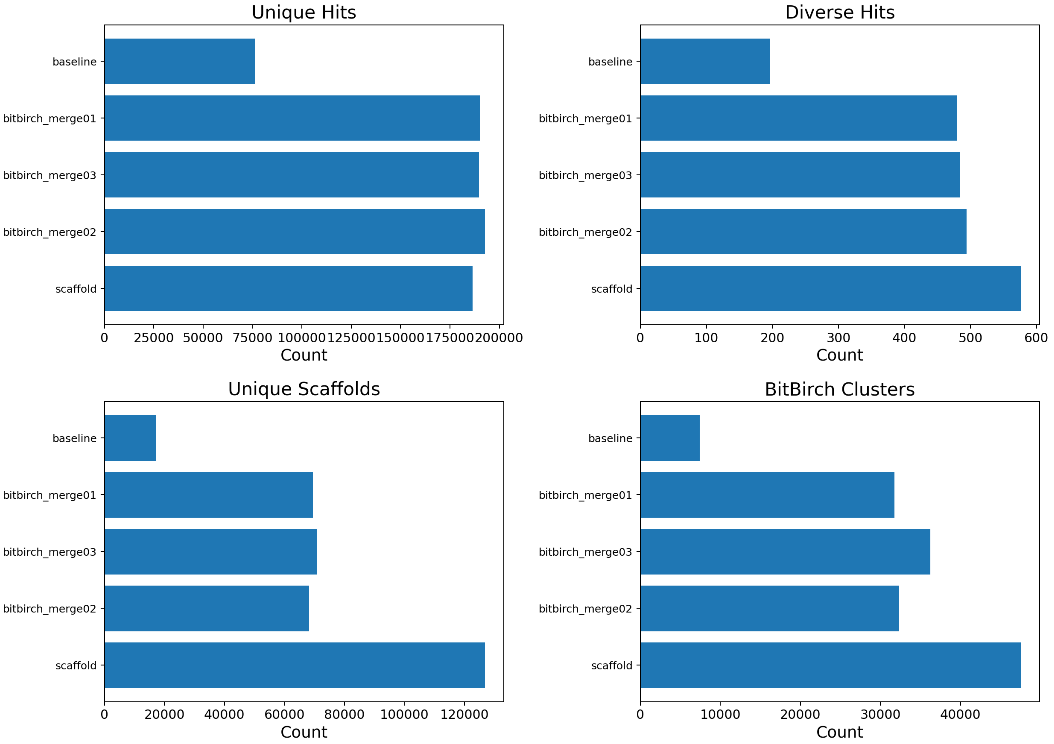


Figure S5: Summary of final diversity metrics after 2000 steps for the ECFP4 threshold scan on DRD2: unique hits, diverse hits, unique Bemis–Murcko scaffolds, and number of populated BitBIRCH clusters.

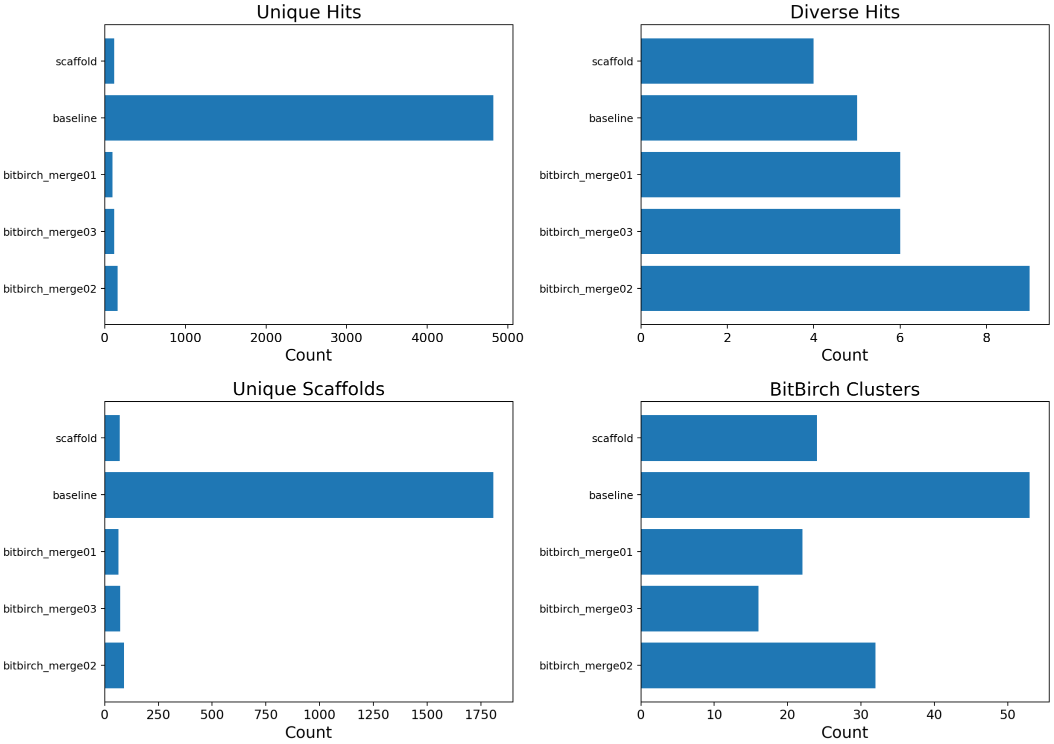


Figure S6: Summary of final diversity metrics after 2000 steps for the ECFP4 threshold scan on JNK3: unique hits, diverse hits, unique Bemis–Murcko scaffolds, and number of populated BitBIRCH clusters.
